# Amygdala-targeted temporal interference electrical stimulation modulates pupil response during threat anticipation

**DOI:** 10.64898/2026.12.11.772734

**Authors:** Yoojeong Choo, Harry Green, Alena Zheng, Heidi Lin, Joshua K. MacMillan, Jason F. Smith, Ines R. Violante, Alexander J. Shackman, Weizhen Xie

## Abstract

**Background:** Anticipating temporally uncertain threat elicits physiological arousal and subjective distress relevant to anxiety. Neuroimaging implicates the amygdala and associated arousal networks in this response, but testing whether noninvasive stimulation of these deep circuits alters threat-induced arousal remains challenging. We tested whether amygdala-targeted transcranial temporal interference stimulation (TIS) modulates anticipatory pupil responses during stimulation, and whether the effect depends on envelope frequency.

**Methods:** Across four experiments in 80 healthy adults, we measured pupil responses during an fMRI-validated uncertain-threat anticipation task. Experiment 1 established greater anticipatory pupil dilation to Threat than Safe cues. Experiments 2-4 compared active and sham amygdala-targeted TIS using a 10-Hz envelope, a carrier-only 0-Hz control, and a 40-Hz envelope control. The primary outcome was the Threat-vs-Safe difference in anticipatory pupil dilation.

**Results:** Active 10-Hz TIS reduced the Threat-vs-Safe pupil difference relative to sham, whereas neither control protocols did. A planned contrast confirmed a larger active-vs-sham reduction under 10-Hz TIS than under both controls. Pre-trial baseline pupil size did not account for this effect. In contrast to the momentary pupil change, block-level distress ratings remained higher for Threat cues and were not modulated by TIS.

**Conclusions:** Amygdala-targeted 10-Hz TIS altered the physiological expression of threat anticipation during stimulation, depending on the frequency of the interfering currents rather than on current exposure alone. Concurrent TIS with physiological readouts offers a way to probe causal contributions of deep affective circuits in behaving humans.

## 1. Introduction

Anticipating a temporally uncertain adverse event elicits physiological arousal and subjective distress [1]. This state becomes debilitating when excessive, constituting a core feature of anxiety [2]. Neuroimaging studies implicate the amygdala and associated arousal networks in threat anticipation [3–5], yet whether engaging the amygdala can alter this state remains difficult to test noninvasively. Here, we combine transcranial temporal interference stimulation (TIS) and pupillometry to test whether stimulation alters momentary physiological expression of threat anticipation.

TIS delivers multiple kilohertz-frequency electric fields with a small frequency offset to generate an amplitude-modulated envelope whose spatial distribution can be configured toward a deep target while reducing modulation of overlying cortex [9]. Human studies support its safety [10–12] and show measurable effects on deep-brain function: hippocampus-targeted TIS modulates neural activity during episodic memory [13] and alters pathological high-frequency activity in epilepsy [14]. Amygdala-targeted TIS has recently been examined as an intervention for depression [6–8]. These studies, however, assessed primarily clinical and/or neuroimaging outcomes, leaving unresolved whether amygdala-targeted TIS alters the moment-to-moment physiological expression of threat-induced arousal as it unfolds. Closing this gap is important for linking neuroimaging correlates of threat anticipation to causal manipulation of the underlying circuitry, a step needed before clinical translation. Addressing it entails resolving two key issues.

First, we need to track anticipatory arousal during stimulation. Subjective distress ratings are usually retrospective, summarizing experience over a trial or block [18]. Skin conductance and heart-rate variability are complementary but also influenced by respiratory, motor, and vascular factors [19,20]. We therefore used pupil size, a temporally precise measure of arousal [21,22], which can be recorded concurrently with TIS. Pupil responses are not specific to the amygdala, given its sensitivity to luminance, cognitive load, and other neuromodulatory effects [15–17], but anatomy suggests a plausible amygdala-pupil link. The central nucleus of the amygdala is the principal source of amygdalar projections to brainstem and spinal cord regions across species [23–28], including pontine nuclei (subcoeruleus, medial parabrachial) [23,29,30] that may influence the sympathetic neurons in the intermediolateral cell column governing pupil dilation [31]. Consistent with this, focal amygdala stimulation dilates the pupil in rabbits [32], ultrasonic perturbation of the amygdala reduces pupil responses to threatening faces in macaques [33], and direct electrical stimulation of amygdaloid regions is associated with pupil dilation in humans [34]. These findings motivate pupil size as a real-time readout of an amygdala-linked arousal system, though not as an index of anatomically specific engagement.

Second, we also need to select an envelope frequency for TIS. Although no prior work has established an optimal modulation frequency for amygdala-targeted TIS, converging evidence points to the alpha range. Human intracranial recordings link directional alpha-band coupling from the amygdala to the hippocampus with changes in emotional memory, an association specific to alpha among the frequencies examined [35], consistent with directed neural communication across regions via alpha coherence [36]. In scalp EEG, conditioned threat cues elicit sustained alpha suppression during anticipation of an aversive outcome [37], and alpha-targeted neurofeedback is associated with altered amygdala-complex connectivity and reduced self-reported arousal in posttraumatic stress disorder [38]. Together, these findings motivated the hypothesis that alpha modulation can affect amygdala-linked circuits underlying threat-induced arousal. We therefore selected a 10-Hz envelope for initial testing, with two active controls to isolate the temporal structure of the current from exposure to it: a carrier-only protocol preserving kilohertz exposure without amplitude modulation [39], and a 40-Hz protocol retaining amplitude modulation and the simulated field distribution while shifting envelope frequency.

We integrated amygdala-targeted TIS with pupillometry while participants performed a modified, fMRI-validated threat-anticipation task [1,4,41,43]. Distinct cues indicated whether to anticipate an aversive (Threat) or benign (Safe) outcome, each delivered at an unpredictable time. Experiment 1 characterized anticipatory pupil responses without TIS. Experiments 2-4 each compared active against sham stimulation within participants, testing the 10-Hz envelope, the carrier-only control, and the 40-Hz control, respectively. Participants received a single protocol, minimizing affective habituation [42] and carryover between protocols [40]. We predicted that 10-Hz TIS would modulate threat-induced pupillary arousal relative to sham, more so than the control protocols.

## 2. Methods

### 2.1. Participants

Eighty healthy adults (19.56 ± 0.27 years, mean ± s.e.m.; 44 females; see **Table 1**) were recruited from the University of Maryland with course credit or monetary compensation under an approved research protocol (IRB #1675). All reported normal or corrected-to-normal vision, with no history of neurological/psychiatric conditions and no current psychoactive medication use.

**Table 1.** TIS protocol parameters and control logic across experiments.

| **Exp.** | ***n*** | **Age<br>(mean ± s.e.m.)** | **Sex<br>(F/M)** | ***f<sub>1</sub>*<br>(Hz)** | ***f<sub>2</sub>*<br>(Hz)** | ***Δf*<br>(Hz)** | **Role** | **Inference** |
|---|---|---|---|---|---|---|---|---|
| 1 | 20 | 19.15 ± 0.28 | 10/10 | - | - | - | Task validation | Paradigm elicits threat-evoked pupil dilation without stimulation |
| 2 | 20 | 21.20 ± 0.93 | 12/8 | 2000 | 2010 | 10 | Target protocol | Tests amygdala-targeting 10-Hz TIS on threat anticipation |
| 3 | 20 | 18.84 ± 0.20 | 13/7 | 2000 | 2000 | 0 | Carrier-frequency control | Controls for kHz carrier exposure, as montage and current held constant |
| 4 | 20 | 19.10 ± 0.23 | 9/11 | 2000 | 2040 | 40 | Envelope frequency control | Controls for frequency-distinct envelope modulation |

*Note*. f1 and f2 represent the frequency for electrode pair 1 and 2 respectively.

Data from 10 additional participants were not included due to eye-tracking failures (e.g., use of contact lenses; 11.1%, 10/90), a rate comparable to prior research [44–46]. Each participant took part in only one of the four TIS protocols following written informed consent. This design (*n* = 20 in each experiment) has 80% power at α = 0.05 to detect Cohen’s *d* > 0.66 in within-subject contrasts [42,47].

### 2.2. Behavioral procedures

Participants completed a modified digit-countdown task [1,3,4]. Each trial comprised a variable-duration anticipation phase followed by either a neutral digit judgment or an affective audiovisual outcome. During anticipation, an upward or downward triangle appeared for 0.75 s, after which digits were presented sequentially over the triangle (0.75 s each). Sequence length varied randomly from 6 to 18 digits (4.5-13.5 s), rendering outcome timing unpredictable. In baseline calibration blocks (**Figure 1A**), the sequence ended with an odd/even judgment about the final digit, independent of the triangle cue. Participants responded with the left or right arrow key within 4 s. In affective blocks (**Figure 1B**), the downward triangle predicted an aversive and the upward triangle a benign audiovisual outcome, each presented for 4 s; participants made no response, so pupil responses were measured without motor confounds. The audiovisual stimuli are described previously [1,4,43]. Every trial ended with an intertrial interval of 2-5.25 s, constrained so that total trial duration was at least 14.5 s. Sequences of fewer than 10 digits received correspondingly longer intervals. Each block comprised 18 trials, with Threat and Safe trials randomly intermixed. Sessions began with 1-2 digit judgment blocks (2 in Experiment 1, 1 in Experiments 2-4) followed by 4 affective blocks. After each block, participants rated the distress associated with each triangle cue on a 1-7 scale.

**Figure 1.**
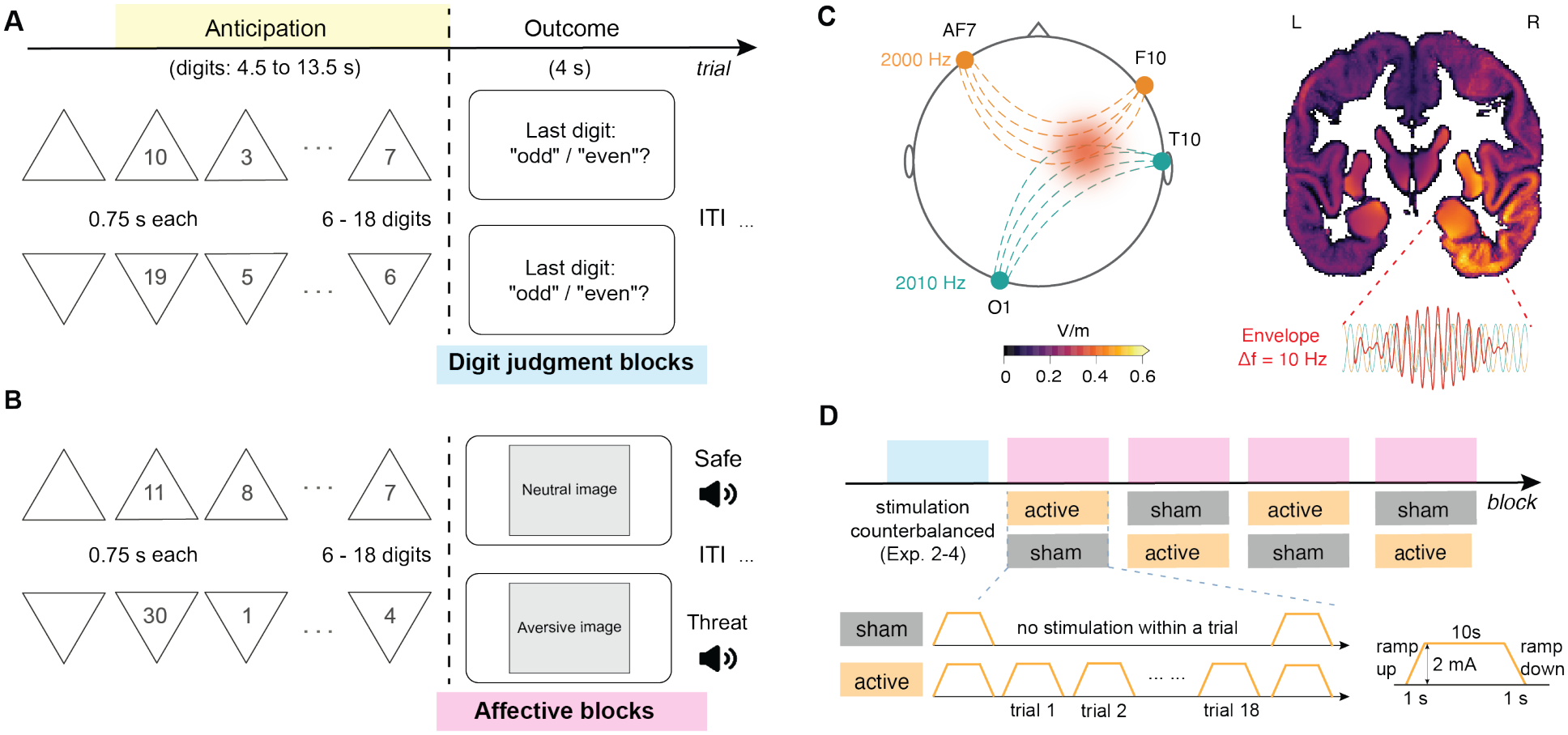
Behavioral task and amygdala-targeted TIS delivery, with simulated field distribution. We used a modified digit-countdown task to elicit anticipatory arousal across digit-judgment blocks (A) and affective blocks (B) in all experiments. In the digit-judgment block, each trial paired a triangle cue with a variable-length digit-anticipation period (0.75 s/digit; 6-18 digits; 3-digit steps), followed by a 4 s odd/even judgment on the final digit and a jittered ITI. Trial structure was the same for the subsequent affective blocks, but the outcome period instead delivered a 4 s audiovisual Safe or Threat stimulus matching the cue. (C) Stimulation montage (AF7-F10, 2000 Hz; T10-O1, 2010 Hz; 2 mA per pair) and simulated TI field. The group-mean envelope magnitude (V/m) at MNI y = -4 is averaged across head models from 18 independent individuals (not study participants), estimated from T1-weighted and diffusion MRI. Fields were strongest in the right anterior medial temporal lobe, including the amygdala and adjacent structures (see **Figure S1** for further details). (D) In Experiments 2-4, sessions comprised one digit-judgment block (blue) and four affective blocks (pink) alternating active/sham stimulation, counterbalanced across participants. Sham blocks received stimulation (1 s ramp-up, 10 s at 2 mA, 1 s ramp-down) only at block onset/offset; active blocks additionally time-locked this profile to cue onset on every trial.

### 2.3. TIS protocols

#### Device

TIS was delivered with a neuroConn Loop-IT device (neuroConn GmbH, Ilmenau, Germany), using two pairs of 2 cm circular conductive rubber electrodes affixed with conductive paste and secured with elastic bands. Each pair delivered a sinusoidal current of 2 mA (peak-to-baseline), corresponding to a current density of 0.64 mA/cm^2^, which is within published safety recommendations [10,11,48].

#### Montage

Electrode montages were optimized using the Temporal Interference Planning Tool [49], with the right amygdala as the target based on its relevance in threat anticipation [3]. The optimization procedure maximized target modulation-envelope magnitude and selectivity while minimizing collateral exposure. The fixed F10-AF7/T10-O1 montage (10-10 EEG International Coordinate System) was selected to maximize generalizability across participants (**Figure 1C**). This montage yields a median modulation-envelope magnitude of 0.68 V/m in the right amygdala of a template brain, with selectivity of 4.53 and collateral exposure of 2.75% (**Table S1**). Simulations in 18 head models from similar-age participants in previous studies [40] indicated that the montage consistently produced modulation in the right amygdala target [50], with lower exposure in lateral regions (**Figure S1**).

#### Pre-stimulation familiarization

Before the task, participants completed a familiarization procedure to assess comfort and tolerability. Stimulation intensity was increased from 0.5 mA to 2 mA in 0.5 mA increments. After each increment, participants reported any sensations (e.g., tingling, itching, burning) and rated tolerability. All participants reported acceptable tolerability at 2 mA.

#### Stimulation parameters and timing

Experiment 1 validated the pupillary measure of anticipatory threat and therefore included no TIS. In Experiments 2-4, participants were assigned to one of three TIS protocols, with no stimulation during the initial digit judgment blocks.

Stimulation was delivered during the anticipatory phase in half of the affective blocks, using an ABAB order counterbalanced across participants (**Figure 1D**). All protocols used the same electrode montage, initial phase (0 degree), and current intensity. They differed only in carrier frequencies: In Experiment 2, carrier frequencies of 2000 Hz and 2010 Hz were applied to the two electrode pairs, producing a 10-Hz envelope at the right amygdala target. In Experiment 3, both electrode pairs were driven at 2000 Hz, producing no amplitude-modulated envelope (hence 0 Hz) and serving as a carrier-frequency control. In Experiment 4, 2000 Hz and 2040 Hz generated a 40-Hz envelope, providing a frequency control.

To minimize differences in stimulation-related sensation between active and sham blocks, all blocks began and ended with a stimulation period delivered on a blank screen (1 s ramp-up, 10 s at target intensity, 1 s ramp-down). This follows standard sham-control logic, where brief stimulation reproduces onset sensations while minimizing physiologically meaningful stimulation during the task-relevant interval [51,52]. Thus, both active and sham blocks included identical block-level onset and offset stimulation.

In active TIS blocks, trial-specific stimulation was triggered at triangle-cue onset. The cue was presented for 0.75 s, overlapping the 1 s ramp-up, after which the digit stream began. Stimulation continued for 10 s at full intensity and ended with a 1 s ramp-down, totaling 12 s from cue onset. TIS thus spanned the full anticipatory period for sequences of 15 digits or fewer, extending into the outcome phase on shorter sequences, and ended before the anticipatory period was complete for longer sequences (**Figure 1D**). Because the total trial duration from cue onset was at least 14.5 s, stimulation always ended at least 2.5 s before the next trial. This timing characteristic occurred equally often in Threat and Safe trials.

Hence, across a single active block, participants received 200 s of TIS at target intensity. In sham blocks, TIS was restricted to 20 s in total (i.e., the initial and final 10 s of a block) and was not time-locked to individual trials. The sham condition thus controlled for electrode placement, device operation, and onset/offset sensations, while omitting trial-specific stimulation during the anticipatory interval [51]. It does not reproduce the temporal profile of active stimulation and should be interpreted as a sensory-matched rather than trial-matched control.

#### Stimulation sensations and adverse event monitoring

Participants were screened for contraindications to transcranial electrical stimulation (e.g., implanted devices, history of seizures) and were monitored throughout the session. Potential adverse events were assessed during familiarization and after each block. All reported sensations were mild, transient, and required no intervention, consistent with established safety profiles for low-intensity transcranial electrical stimulation [10,48]. At the end of each block, participants rated stimulation sensations on a 0-7 scale (0 = none, 7 = extreme) and were encouraged to describe the sensations verbally. No serious adverse events occurred, and no participant requested termination due to stimulation.

### 2.4. Pupil preprocessing and analysis

Pupil data were recorded with an EyeLink 1000 eye tracker (SR Research Ltd., Ontario, Canada) at a sampling rate of 500 Hz in a dimly lit room. Data were processed using established pipelines [15,53]. First, trials with more than 50% interpolated samples were excluded (11.2% ± 1.8% of trials). The cleaned continuous signal was standardized within each block to minimize slow drifts and allow direct comparison across participants. Key results were unchanged when this step was omitted (see **Results**). Second, we subtracted the mean pupil diameter during the 1 s pre-trial interval centered on the ITI before trial onset. For time-resolved analyses, pupil epochs were extracted from 10 s before to 0.2 s after sequence termination. Time zero corresponded to onset of the odd/even prompt in baseline blocks and of the affective audiovisual outcome in affective blocks. For window-based analyses, anticipatory pupil responses were quantified as mean baseline-corrected pupil diameter during the final 4.5 s of the digit sequence. Because this interval was present on every trial regardless of sequence length, it provided a consistent measure of sustained arousal elicited by uncertainty during the digit sequence (**Figure S2**). Mean anticipatory pupil diameter was calculated separately for Threat and Safe trials.

### 2.5. Statistical analyses

Statistical analyses were conducted within each experiment using 2 (Stimulation: Active vs. Sham) by 2 (Cue: Threat vs. Safe) repeated-measures ANOVAs and paired-sample *t-*tests. To compare threat-induced pupil responses across protocols, we computed each participant’s active-minus-sham change in the Threat-vs-Safe pupil difference and tested a planned contrast across the 10 Hz, 0 Hz carrier-only, and 40 Hz protocols (weights -2, +1, +1), specified prior to data collection [54]. The same contrast was applied to the active and sham conditions separately to characterize the source of this difference. Pupil-distress coupling was assessed using repeated-measures correlations [55]. All statistical tests were two-sided with α = .05.

## 3. Results

### 3.1 Pupil responses did not differ detectably across experiments in digit blocks

Before testing TIS effects, we examined anticipatory pupil responses to the visual cues during the initial digit judgment blocks with no stimulation or affective influences. Participants performed the odd/even judgments with high accuracy (98.1 ± 0.6 %; median RT = 1280 ± 38 ms; **Table S2**), indicating their engagement with the digit streams. The overall pupil traces appear comparable between cue types in all experiments (**Figure 2**). A 4 (Experiment) by 2 (Cue) mixed-effects ANOVA on the averaged pupil size in the final 4.5 s of the digit sequence revealed no significant main effect of Experiment (*F*(3, 76) = 0.98, *p* = 0.40, *η_p_^2^* = 0.037), Cue (*F*(1, 76) = 0.97, *p* = 0.33, *η_p_^2^* = 0.012), nor their interaction (*F*(3, 76) = 0.32, *p* = 0.81, *η_p_^2^* = 0.013). Distress ratings to these visual cues at the initial digit blocks were similarly low and also did not differ by Experiment, Cue, or their interaction (all *p’s* >=.12). The triangle cues therefore elicited comparable pupil and subjective responses across experiments before affective outcomes or trial-locked stimulation were introduced.

**Figure 2.**
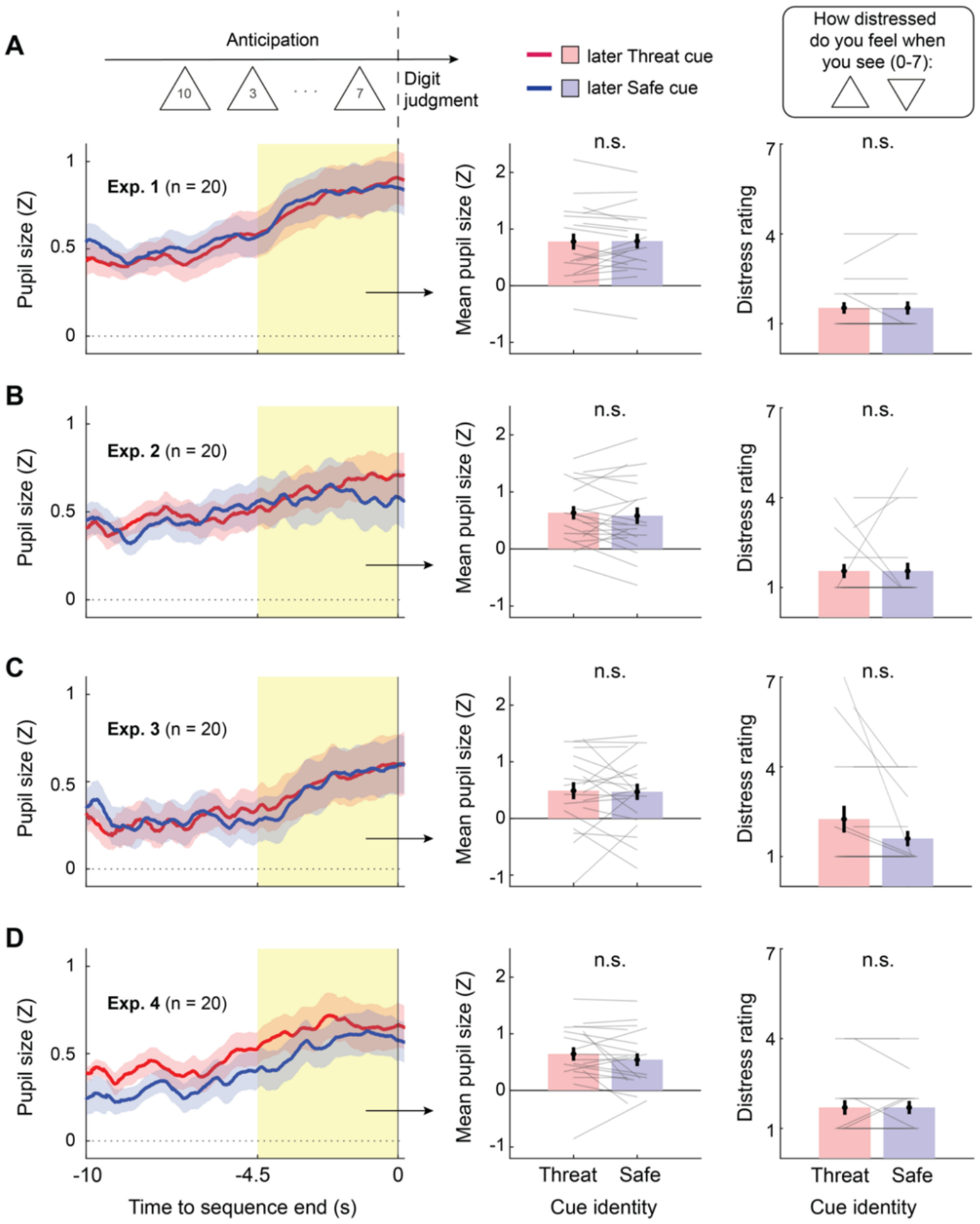
Anticipatory pupil and subjective distress responses are matched across visual cues during the digit judgment block. Each row shows one experiment (A: Experiment 1, no stimulation; B: Experiment 2, 10 Hz TIS; C: Experiment 3, 0 Hz carrier-only control; D: Experiment 4, 40 Hz control). Left: pupil size time-locked to the end of the digit sequence, plotted separately for trials with the safe cue (upward triangle) versus the threat cue (downward triangle), noting that at this stage these cues are not yet informative of the affective outcomes in the subsequent affective blocks and therefore should not reliably produce anticipatory arousal differences. Shading indicates s.e.m. across participants; the yellow region marks the −4.5 to 0 s window used for the bar plots. Middle: mean pupil diameter within the measurement window. Right: subjective distress ratings for each cue, collected at the end of the block. Bars show group means ± s.e.m.; gray lines connect individual participants. Neither pupil diameter nor distress ratings differed between threat and safe cues in any experiment. n.s. = not significant.

### 3.2 Temporally uncertain threat increased anticipatory pupil responses without TIS

Experiment 1 characterized the effect of temporally uncertain threat on anticipatory pupil responses in the absence of any stimulation. During the affective blocks, the downward triangle preceded aversive audiovisual outcomes (Threat) and the upward triangle preceded benign outcomes (Safe). Pupil size increased steadily across the anticipatory interval under both cues, tracking the temporal uncertainty of the progressing digit stream as in the digit judgment blocks (**Figure 3A-B**). Critically, pupils dilated further under Threat than Safe cues before outcome delivery (**Figure 3B**), consistent with a threat-induced arousal response to the prospect of an aversive outcome [1].

**Figure 3.**
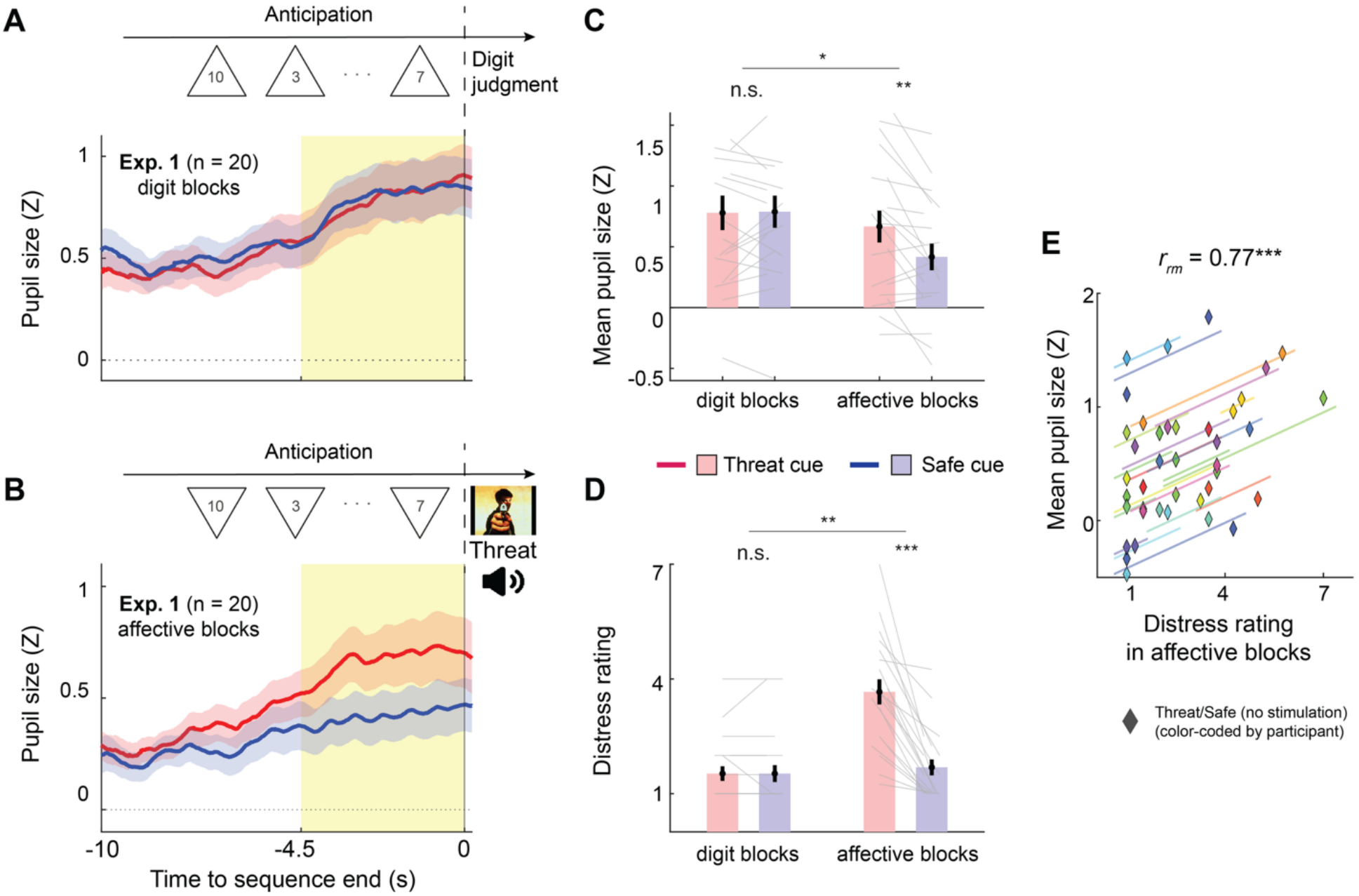
Data from Experiment 1 show that pupil responses and subjective distress ratings differentiate threat from safe cues only once cue meaning is induced. (A) Pupil size time-locked to the end of the digit sequence during digit judgment blocks, before cue identity is informative (same as Figure 2A). (B) Same format for affective blocks, once affective outcomes were introduced. (C) Mean pupil size in the -4.5 to 0 s window (yellow shading in A and B), compared across digit-judgment vs. affective blocks and threat vs. safe cues. (D) Same format for distress rating. Threat cues produced larger pupil dilation and higher distress ratings only after affective outcomes were introduced. (E) A repeated-measures correlation showed a significant association between distress rating and pupil size in affective blocks (*r_rm_* = 0.77, p < 0.001), indicating that the more objective pupil measure and the subjective rating both track the negative arousal associated with threat anticipation. Shaded areas and error bars represent s.e.m. across participants; in (E), each color-coded line and dot represents one participant’s data and fit. \**p* < 0.05, \*\**p* < 0.01, \*\*\**p* < 0.001, n.s. = not significant.

Averaging pupil size over the last 4.5 s of the digit stream, this pattern manifested as a Block (digit judgment vs. affective) by Cue (Threat vs. Safe) interaction (*F*(1,19) = 8.65, *p* = 0.0084, *η_p_^2^* = 0.313), alongside main effects of Block (*F*(1,19) = 4.99, *p* = 0.038, *η_p_^2^* = 0.208) and Cue (*F*(1,19) = 8.51, *p* = 0.0088, *η_p_^2^* = 0.309). The significant Threat-vs-Safe difference was absent in digit blocks (*t*(19) = -0.18, *p* = 0.86, Cohen’s d = -0.04), but present after affective outcomes were introduced (*t*(19) = 3.61, *p* = 0.0019, Cohen’s d = 0.81; **Figure 3C**).

Subjective distress ratings followed the same pattern: the two cues were rated identically during digit blocks (*p* > .99, Cohen’s d < 0.01), but diverged sharply once affective outcomes were introduced (*t*(19) = 7.43, *p* < 0.001, Cohen’s d = 1.66; **Figure 3D**). Pupil and rating measures also tracked each other within subjects during the affective blocks (*r_rm_* = 0.77, *p* < 0.001; **Figure 3E**), suggesting that the anticipatory pupil response tracks self-report distress [56].

### 3.3 TIS at 10 Hz modulated threat-related anticipatory pupil responses

Experiment 2 examined amygdala-targeted TIS at a 10-Hz envelope frequency, using the same design as Experiment 1 but with active and sham stimulation alternating across affective blocks and active stimulation delivered during the anticipatory interval within each trial.

Replicating the threat-related anticipatory pupil responses observed in Experiment 1, the Threat-vs-Safe pupil difference in the last 4.5 s of the digit stream was reliable under sham stimulation (*t*(19) = 3.84, *p* = 0.0011, Cohen’s d = 0.86). However, this effect was not statistically significant under active 10-Hz stimulation (*t*(19) = -1.18, *p* = 0.25, Cohen’s d = - 0.26; **Figure 4A**). The Stimulation (active vs. sham) by Cue (Threat vs. Safe) interaction was significant in the affective blocks (*F*(1,19) = 14.17, *p* = 0.0013, *η_p_^2^* = 0.427; **Figure 4B**), while neither main effect reached significance (Stimulation: *F*(1,19) = 0.14, *p* = 0.72, *η_p_^2^* = 0.007; Cue: *F*(1,19) = 3.33, *p* = 0.084, *η_p_^2^* = 0.149). These findings were preserved when using raw pupil units (**Table S3**) and could not be accounted for by baseline pupil size differences during pretrial periods (see **Supplementary Information**). Active 10-Hz amygdala-targeted TIS therefore modulated the anticipatory arousal induced by temporally uncertain threat, robust to analytical choices.

**Figure 4.**
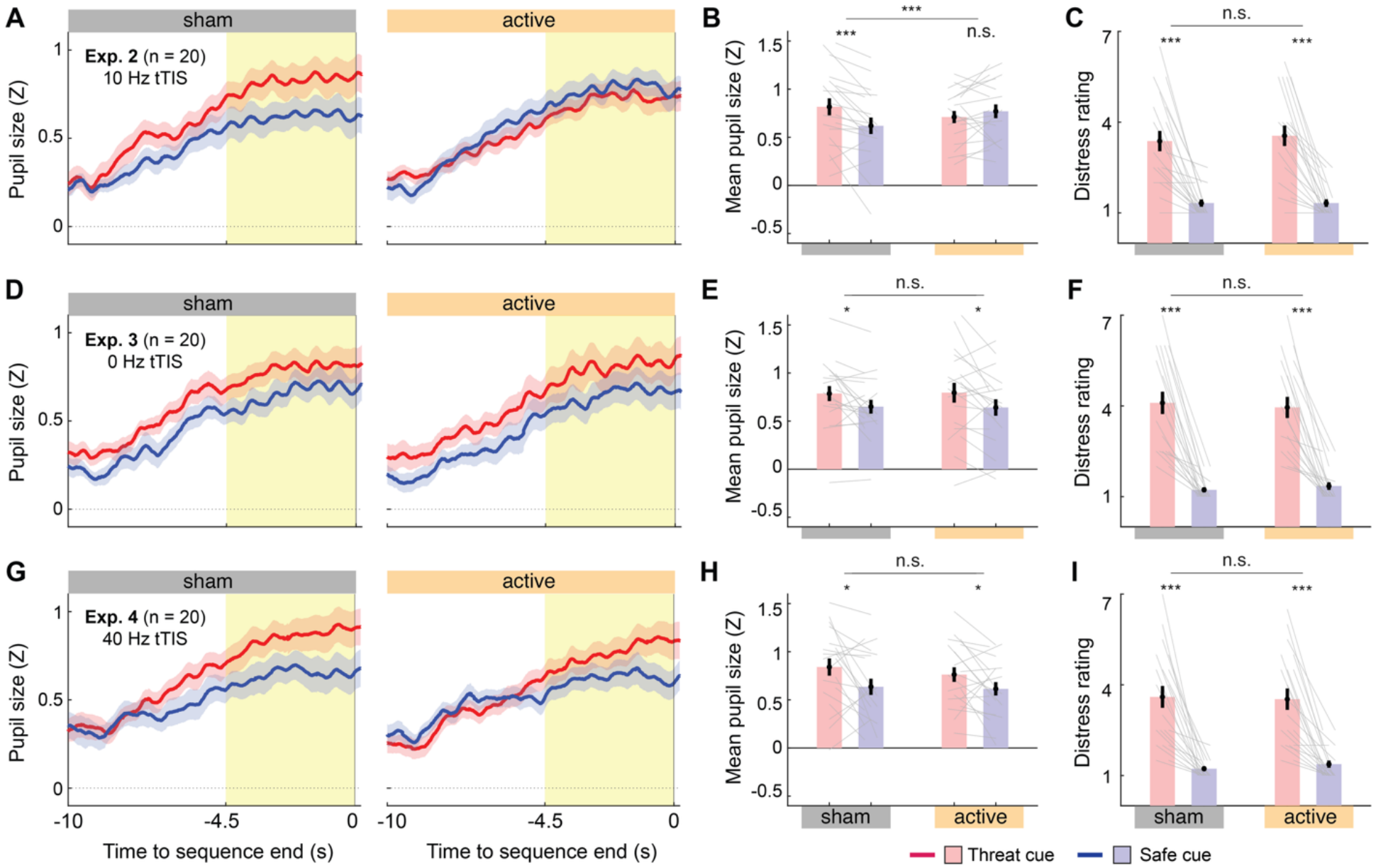
Anticipatory pupil and distress-rating responses to threat vs. safe cues under different TIS protocols. Each row shows one experiment (A-C: Experiment 2, 10 Hz TIS; D-F: Experiment 3, 0 Hz carrier-only active control; G-I: Experiment 4, 40 Hz frequency control). (A, D, G) Pupil size time-locked to the end of the digit sequence during affective blocks, shown separately for sham (left) and active (right) stimulation. Shading indicates s.e.m. across participants; the yellow region marks the -4.5 to 0 s measurement window. (B, E, H) Mean pupil diameter within that window, compared between threat and safe cues under sham and active stimulation. (C, F, I) Distress ratings for the same comparison. Bars show group means ± s.e.m.; gray lines connect individual participants. The threat-safe pupil difference was diminished under active stimulation only in the 10 Hz protocol (Experiment 2), although distress ratings differentiated threat from safe cues under both stimulation conditions in all three experiments. \**p* < .05, \*\**p* < .01, \*\*\**p* < .001, n.s. = not significant.

Subjective distress ratings remained higher for Threat than Safe cues under both stimulation conditions (**Figure 4C**), indicating that self-report ratings remained sensitive to the acquired cue-outcome association under active 10-Hz TIS (**Table S4**). However, under the influence of 10-Hz TIS, within-subject coupling between pupil response and distress rating became unreliable across affective blocks (*r_rm_* = 0.27, *p* = 0.24; **Figure S3**).

### 3.4 Carrier-only and 40 Hz active controls did not reproduce the 10-Hz TIS effect

Experiments 3 and 4 tested whether the effect observed under 10-Hz TIS could be attributed to kilohertz-frequency carrier exposure alone or to envelope modulation at a different frequency (e.g., 40 Hz), while preserving the montage, current intensity, initial phase, block structure, task, and outcome measures used in Experiment 2.

In contrast to 10-Hz TIS, neither active control protocol reliably altered the Threat-vs-Safe pupil difference (**Figure 4D** & **4G**). The Threat cue significantly increased pupil response relative to the Safe cue over the last 4.5 s in both Experiment 3 (*F*(1, 19) = 9.09, *p* = 0.0071, *η_p_^2^* = 0.324) and Experiment 4 (*F*(1, 19) = 9.55, *p* = 0.0060, *η_p_^2^* = 0.334), and these effects held individually within both the active and sham conditions (all *p’s* < 0.05; **Figure 4E** & **4H**). Neither the main effect of Stimulation nor the Stimulation × Cue interaction was significant in either control experiment (all *p’s* > 0.25).

Of primary interest, we asked whether 10-Hz TIS modulated threat-related pupil responses differently from the two active control conditions. For each participant, we computed the active-vs-sham effect on threat-induced pupil responses (i.e., Threat – Safe) over the last 4.5 s, which isolates stimulation protocol from stable between-subject differences. The planned contrast across Experiments 2-4 (weights -2, +1, +1) comparing active 10-Hz TIS against the two active controls combined was significant, indicating a larger reduction in the threat-induced pupil response under 10-Hz TIS (*t*(57) = 2.19, *p* = 0.033, Cohen’s d = 0.49). Separating this effect by condition, the same contrast applied to the active stimulation condition alone also showed a smaller threat-induced pupil response under 10 Hz TIS than under the two active control protocols (*t*(57) = 2.81, *p* = 0.0069, Cohen’s d = 0.63). The corresponding contrast on the sham condition, however, was not significant (*t*(57) = -0.31, *p* = 0.76, Cohen’s d = -0.07), indicating that the protocol difference emerged primarily under active stimulation (**Figure S4**). Together, these results indicate that among the protocols tested, 10-Hz TIS led to a greater modulation of the threat-induced pupil response.

Subjective distress ratings in Experiments 3-4 also remained higher for Threat than Safe cues under both active and sham stimulation conditions (**Figure 4F** **& 4I**; also see **Table S4**), with no significant effect of stimulation in either experiment (all *p’s* > 0.20). These distress ratings aggregated across trials in a block likely reflect the acquired cue-outcome association rather than momentary fluctuations in arousal. Yet, unlike Experiment 2, within-subject coupling between pupil response and distress rating remained reliable when pooled across affective blocks (Experiment 3: *r_rm_* = 0.56, *p* = 0.0080; Experiment 4: *r_rm_* = 0.49, *p* = 0.024), closer to what was observed in Experiment 1 in the absence of stimulation (**Figure S3**).

### 3.5 Perceived stimulation sensations did not follow the pupil effect under 10-Hz TIS

Finally, we assessed whether perceived cutaneous sensation could account for the pupil findings. Participants rated stimulation-related sensations after each affective block. Across Experiments 2-4, mean ratings ranged from 0.6 to 2.0 on a 0-7 scale. Within each protocol, ratings were numerically higher in active than sham blocks (**Figure S5**), but these differences were not statistically significant (all *p’s* ≥ 0.17). Pooling across all 60 participants, active stimulation produced a small increase in ratings relative to sham, but this increase was equivalent across the three protocols (Stimulation × Protocol interaction: *F*(2,57) = 0.11, *p* = 0.89, *η_p_^2^* = 0.004) and did not follow the planned contrast that characterized the pupil data (*t*(57) = -0.41, *p* = 0.68, Cohen’s *d* = -0.11; see **Table S5** for details). Because the Threat-vs-Safe pupil effect followed the specific contrast across TIS protocols while the sensory increase did not, a general increase in mild perceived stimulation intensity from sham to active stimulation is unlikely to explain the pupil effect under 10-Hz TIS.

## 4. Discussion

These findings provide pupillary evidence that amygdala-targeted 10-Hz TIS modulates arousal during the anticipation of temporally uncertain threat. Threat cues elicited greater anticipatory pupil dilation than Safe cues under sham and no-stimulation conditions, providing a readout against which to test TIS effects. Active 10-Hz TIS reduced this response more than the average reduction across the carrier-only and 40-Hz controls (**Figure 5**), indicating that the effect depends on the temporal structure of the interfering currents.

**Figure 5.**
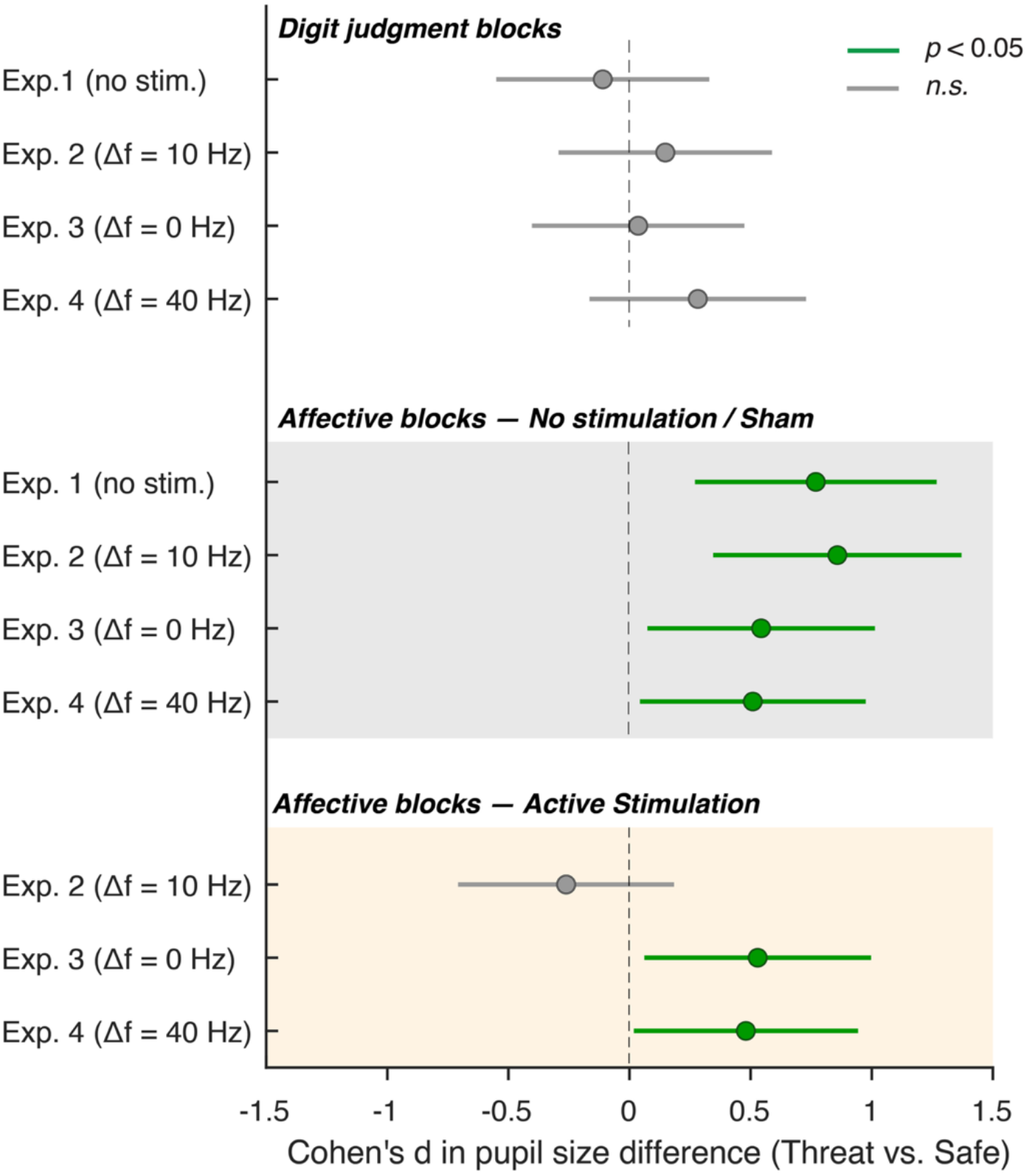
Effect sizes for Threat-Safe differences in anticipatory pupil responses across experiments and task blocks. Forest plot showing within-participant effect sizes (Cohen’s d) and 95% confidence intervals for the Threat-vs-Safe difference in anticipatory pupil responses across experiments. Effect sizes are shown for the digit judgment block and, following threat introduction, for the affective block during sham/no stimulation and active stimulation. Positive values indicate greater pupil dilation for Threat than Safe cues. Green indicates a significant Threat-vs-Safe difference (*p* < 0.05); gray indicates a nonsignificant difference. Experiment 1 involved no stimulation and is grouped with the sham conditions for visualization because neither involved trial-locked stimulation.

This pattern is consistent with prior evidence linking amygdala perturbation and pupil responses [32–34] and with the alpha-range rationale behind the protocol [35–38]. With three envelope frequencies tested in independent groups and no concurrent neural recording, however, we cannot establish whether 10-Hz TIS entrained endogenous alpha activity, altered local excitability, or acted otherwise [39]. What the design supports is that amygdala-targeted 10-Hz TIS alters engagement of an arousal system during threat anticipation, measured while stimulation was delivered rather than after the fact, resolving a temporal contingency difficult to obtain with clinical/neuroimaging outcomes [6–8].

Notably, the reduction in threat-induced pupil response was not accompanied by detectable change in subjective distress. The two readouts differ in temporal character (momentary vs. retrospective) and likely neural substrates [57,58], and direct electrical stimulation of the human amygdala similarly alters autonomic measures without consistent change in reported experience [59]. We therefore treat them as complementary readouts. The self-report null does not establish that stimulation spared subjective experience, nor distinguish a genuine dissociation from differing sensitivity of the two measures [56].

Two alternative accounts warrant consideration. First, modeling indicates the field was not confined to the amygdala (**Figure S1**), with the adjacent regions receiving exposure at similar magnitude, as expected for two-pair TIS, which reaches deep structures with limited focality [60,61]. Exposure alone, however, does not imply frequency-sensitive effects. For example, although the hippocampus has its own plausible route to autonomic arousal (see **Supplementary Information**), a hippocampal contribution is less parsimonious: the task requires no memory retrieval, involves limited stimulus novelty, and fMRI validations of this paradigm report robust engagement of the dorsal amygdala without comparable hippocampal responses. Pupil size cannot distinguish these sources, and adjudicating them will require concurrent recording or montages weighting the two structures differentially. Second, the effect could arise peripherally, as retinal ganglion cells follow low-frequency modulation and transcranial currents evoke phosphenes [62–64]. Yet, no participant reported flicker or visual disturbance. Furthermore, stimulation was identical on Threat and Safe trials within an active stimulation block, so potential peripheral drive was matched across cues and cannot selectively reduce the Threat-vs-Safe difference.

Additional caveats motivate future work. First, although sensation ratings were low and similar across protocols, block-level sham does not match the timing of trial-locked stimulation. Trial-locked sham would provide a better control in follow-up studies. Second, independent groups avoided carryover but left cohort differences uncontrolled. Within-subject designs could address this but require measures to account for affective habituation [42]. Finally, testing alpha and spatial specificity will require denser frequency sampling, cortical control targets, concurrent recording, and individualized montages. These extensions could refine amygdala-targeted TIS protocols for future mechanistic and clinical work.

## Author Contribution

Conceptualization: WX, IRV, AJS; Methodology: WX, IRV, JFS, AJS; Software: YC, HG, WX; Validation: YC, HG; Formal analysis: YC, HG; Investigation: YC, HG, AZ, HL, JKM; Resources: WX, IRV, JFS, AJS; Data Curation: YC, WX; Writing – Original Draft: YC, WX; Writing – Review & Editing: YC, HG, WX, IRV, AJS; Visualization: YC, HG, WX; Supervision: WX; Project Administration: YC, WX; Funding Acquisition: WX.

## Acknowledgement

This work was supported by a NARSAD Young Investigator Grant from the Brain & Behavior Research Foundation (PI: W. Xie), research grants from the National Institutes of Health (R00NS126492, PI: W. Xie; R01AA031261, R01AA030042, and R01MH131264, PI: A. Shackman), and a summer fellowship to A. Zheng from the McNair Scholars Program at the University of Maryland. I.R. Violante is supported by the Biotechnology and Biological Sciences Research Council (BB/Y011856/1).

## Data and code availability

De-identified data and annotated code are available at https://doi.org/10.5281/zenodo.23290159.

## Declaration of generative AI use

The experimental design and analytic framework were co-designed by WX and AJS. Original drafts of code, figures, tables, and the manuscript were created by WX, YC, and HG. Claude (Opus 4.8; default parameters) was used to harmonize data analysis scripts across experiments, assist with statistical verification and data visualization (e.g., adjustment of color and figure elements), and check grammar and spelling. After using this tool, the authors reviewed and edited the content as needed and take full responsibility for all analyses, content, and conclusions.

