## Supplementary Materials for "Amygdala-targeted temporal interference electrical stimulation modulates pupil response during threat anticipation"

### Supplementary Information

#### Distribution of the simulated TIS electrical field

Simulations summarized in **Figure S1** across 18 realistic head models built from T1-weighted and diffusion MRI scans show the expected field distribution of the study montage. Because these head models are from an independent cohort [1], these simulations do not establish the TIS dose each participant in the current study received. Yet the pattern was consistent across the 18 head models despite individual differences in anatomy and white-matter anisotropy, which suggests it generalizes to comparable samples.

The field was not confined to the amygdala, in that the adjacent hippocampus and ventral temporal cortex also received electrical field exposure. This is expected for two-pair TIS, which can reach deep structures but its spatial focality is constrained by trade-offs between stimulation strength and collateral impact, structural properties of the brain tissues near the target location, and feasibility for electrode placement [2,3]. Our current montage was chosen *a priori* with a planning tool that balances field strength, selectivity and off-target exposure under practical electrode-placement constraints (see **Table S1** for details), rather than maximizing any single criterion [4]. We therefore consider our results as the feasibility of amygdala-targeted TIS in modulating right anterior medial temporal lobe circuits that include the amygdala, rather than as amygdala-specific effects. Critically, simulated field magnitude also does not establish a physiological effect. Here, evidence for engaging the targeted amygdala-linked arousal circuitry comes from the pupillary outcomes. Individually optimized and active control montages will be needed to isolate amygdala-specific contributions, along with neural recording during TIS.

#### Alternative accounts for the observed pupil response under TIS

Field modeling indicates that exposure was not confined to the amygdala (**Figure S1**), so neighboring medial temporal structures warrant consideration. The anterior hippocampus is the most plausible alternative, because it has a route to pupillary control of its own. The anterior hippocampus does not directly project to the IML cell column that proximally controls pupil dilation [5]. However, it does project to the lateral hypothalamus [6], where orexin neurons exert bidirectional control over pupil size via the locus coeruleus and adjacent subcoeruleus [7], and subcoeruleus projects to IML [8]. This suggests a plausible chain: anterior hippocampus → lateral hypothalamus → subcoeruleus → IML → superior cervical ganglion → iris dilator. Critically, it converges on the same pontine relay as the central-nucleus route described above, so pupil size alone cannot distinguish the two sources. Other exposed regions are weaker candidates. Entorhinal and lateral temporal cortices receive comparable field, but neither has a documented directly descending projection to sympathetic pupillary control. Their influence could be indirect [9], most plausibly through the amygdala or hippocampus themselves, considering that the entorhinal cortex functions as the primary bridge and communication hub between the hippocampus and the rest of the cerebral cortex [10].

Nonetheless, two features of the present study make a hippocampal contribution less parsimonious: the task requires no memory retrieval beyond the acquired cue-outcome association, and fMRI validations of this paradigm report robust engagement of the dorsal amygdala without comparable hippocampal responses [11–13]. Nonetheless, these are arguments from task structure rather than from measurement. Adjudicating these accounts will require concurrent recording during stimulation, montages that weight the two structures differentially, or tasks designed to dissociate their contributions.

#### Pre-trial baseline could not account for the observed pupil effect

As baseline pupil size can be modulated by various task-related factors, we examined the extent to which the pre-trial baseline is modulated by threat-related task stimuli and TIS. We averaged the uncorrected pupil signal over the intertrial interval, prior to baseline correction. Pre-trial baseline pupil size showed no systematic effect of affective cue (Threat vs. Safe; all $p\text{'s} \geq 0.44$), of stimulation (active vs. sham; all $p\text{'s} \geq 0.37$), or of their interaction (all $p\text{'s} \geq 0.09$) in any protocol. Because the baseline did not differ reliably across conditions, whereas a significant threat-anticipatory pupil response emerged only under the 10-Hz protocol, the baseline cannot account for the observed pupil effect. Consistent with this, the 10-Hz pupil interaction remained significant with the baseline interaction entered as a covariate ($t(18) = -4.27$, $p < 0.001$).

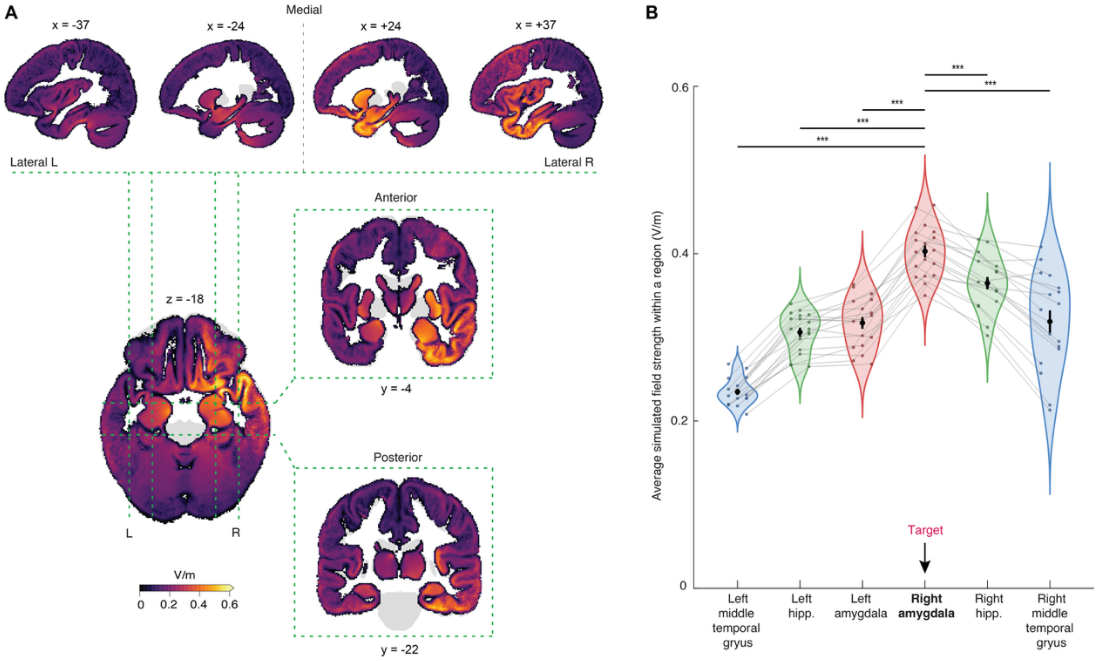


***Supplementary Figure S1.*** **Simulated TI electric fields for the study montage in an independent cohort.** (A) TI fields were simulated with TI-Toolbox (v2.2.4) [14] and SimNIBS/CHARM [15,16] in 18 individuals who were not part of the current study but had T1-weighted and diffusion MRI and were comparable in demographic profile to the study participants [1]. Each head model used the study montage (AF7-F10, 2000 Hz; T10-O1, 2010 Hz; 2 cm diameter circular electrodes, 2 mA per pair), with anisotropic white-matter conductivity derived from each individual’s diffusion MRI, matching the conductivity assumptions of the TI Planning Tool simulations in **Table S1**. Individual envelope-magnitude maps were transformed to MNI space and averaged. Exposure was broadly distributed but right-lateralized, with the right anterior and medial temporal lobe including the amygdala, hippocampus, and adjacent cortex receiving higher fields than homologous left-hemisphere regions and than lateral temporal cortex. (B) For comparison, we contrast the mean field strength (V/m) in six *a priori* regions of interest, namely the amygdala, the adjacent hippocampus, and the lateral temporal cortex beneath the temporal electrode. Violins show the distribution across head models, dots and connecting lines show individual models, and black markers show mean ± s.e.m. The right amygdala target received $0.40 \pm 0.01$ V/m, 25% to 74% more than the left amygdala ($0.32 \pm 0.01$), left hippocampus ($0.31 \pm 0.01$), and left and right middle temporal gyri ($0.23 \pm 0.004$ and $0.32 \pm 0.01$). Even for the immediately adjacent right hippocampus ($0.36 \pm 0.01$), target exposure was about 10% higher. All five comparisons were significant after correction for multiple comparisons (all $p\text{’s} < 0.001$), and the target ranked highest among the sit plotted regions in every one of the 18 head models. Across whole-brain atlas regions, the right amygdala fell in the top 10% by mean field strength, with appreciable exposure also reaching adjacent right anterior and medial temporal structures, as expected for a two-pair TI montage [2,3]. Although these simulations therefore do not establish focal targeting of the amygdala, they indicate that the montage delivers consistent, lateralized exposure to the target and its immediate neighbors (see **Supplementary Information** for further discussion). ***$p\text{’s} < 0.001$.

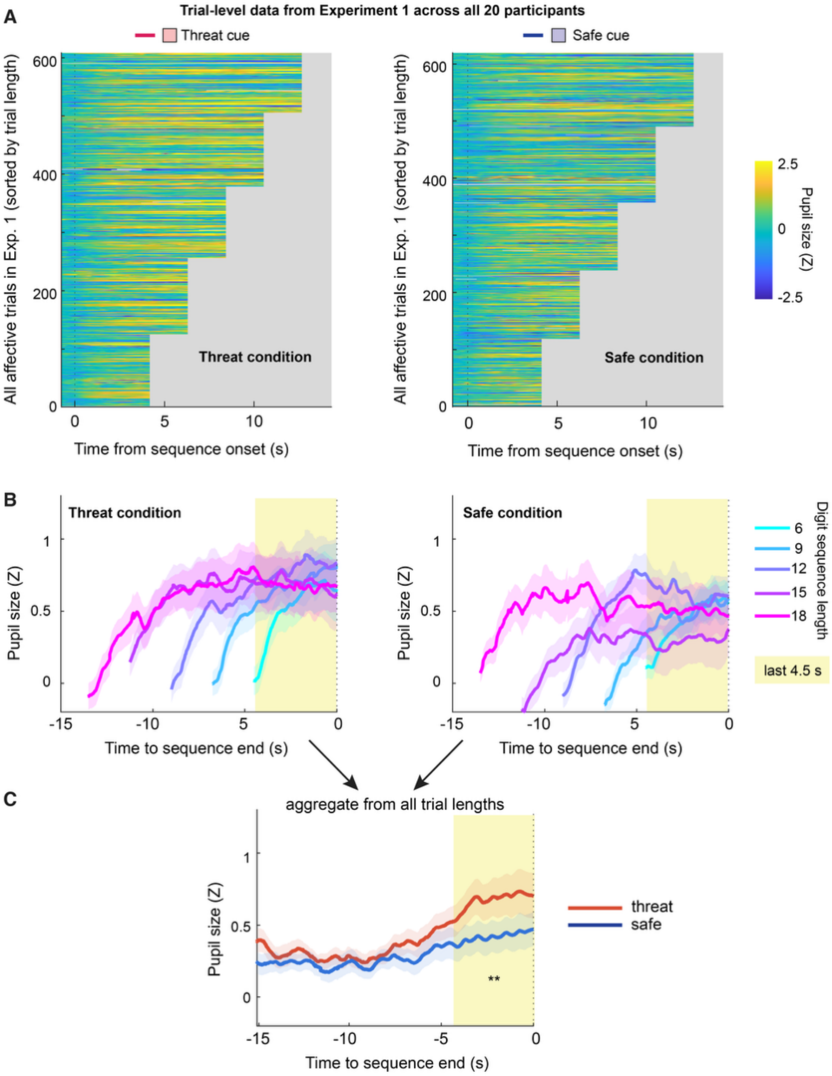


***Supplementary Figure S2*. The last 4.5 s of the digit sequence constitutes a reasonable measurement window for pupil-linked anticipatory arousal**. Experiment 1 is shown here as a representative example; the same pattern held across the other three experiments. (A) Trial-level pupil traces time-locked to trial onset from all 20 participants in Experiment 1, plotted separately for trials signaled by the threat cue (left) and the safe cue (right), sorted by digit sequence length (each trial masked past its own end, shown in gray). These raw trial-level data are the basis for the averaged effects shown in panels B-C. (B) The same trials binned by exact sequence length (6-18 digits; 3-digit steps) and time-locked to sequence end, shown separately for threat and safe conditions. Regardless of how long a given sequence was, pupil size rises across the sequence and converges to a similar sustained level within the last 4.5 s before sequence end (corresponding to the shortest trial length), indicating that anchoring the measurement window to sequence end, rather than sequence onset, captures comparable anticipatory activity across trials of different total duration. (C) Aggregating across all sequence lengths within that same -4.5 to 0 s window yields a robust threat-safe pupil difference (**$p < 0.01$). Together, these data show that the -4.5 to 0 s window captures the sustained portion of the anticipatory pupil response, providing a common analysis window across different digit sequence lengths.

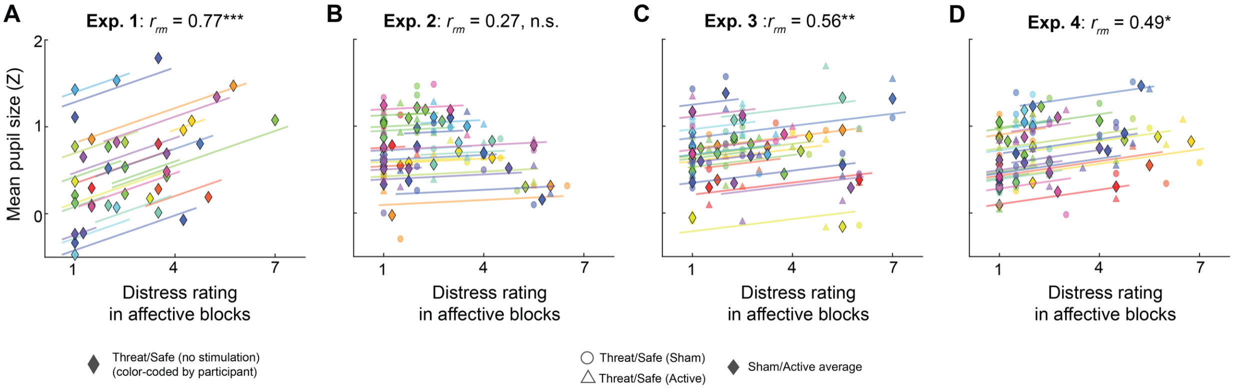


***Supplementary Figure S3*. Within-subject correlation between distress rating and anticipatory pupil size in affective blocks, across all four experiments**. (A) Experiment 1 (no stimulation): each diamond is one participant’s Threat/Safe pair, color-coded by participant, with colored lines showing each participant’s fit from a repeated-measures correlation ($r_{rm}$). (B-D) Experiments 2-4: circles = Threat/Safe under sham stimulation, triangles = Threat/Safe under active stimulation, filled diamonds = the sham/active-averaged Threat/Safe value that anchors each participant’s fit line. The fit itself is computed on the averaged data. When data from all affective blocks were aggregated, distress rating and pupil dilation were significantly correlated in Experiment 1 ($r_{rm} = 0.77, p < 0.001$), Experiment 3 ($r_{rm} = 0.56, p = 0.008$), and Experiment 4 ($r_{rm} = 0.49, p = 0.024$), but not in Experiment 2 ($r_{rm} = 0.27, p = 0.24$), the one experiment in which active stimulation abolished the Threat-vs-Safe pupil differentiation despite preserved differentiation in subjective distress ratings (**Figure 4B-C**), consistent with the pupil-rating coupling breaking down specifically when the underlying threat/safe distinction is no longer present. An exploratory breakdown by stimulation condition showed that this disruption primarily occurred under active stimulation ($r_{rm} = -0.32, p = 0.15$), while the coupling remained robust under sham stimulation ($r_{rm} = 0.49, p = 0.024$). The difference between the two effect sizes was significant based on a permutation test that shuffled the condition labels randomly across 10,000 iterations ($p = 0.0041$).

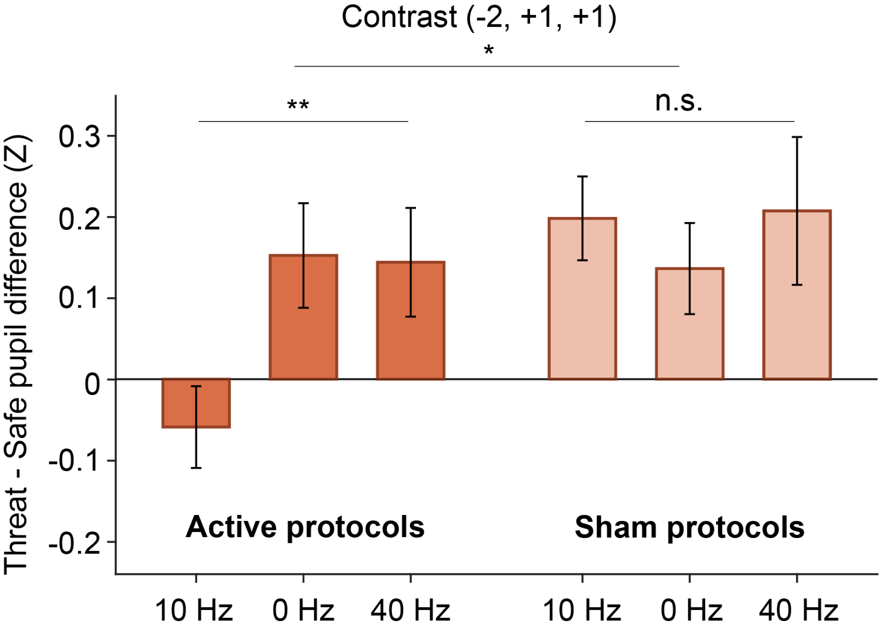


***Supplementary Figure S4*. Frequency-specific modulation of the threat-related pupil response under active stimulation.** Mean Threat-vs-Safe pupil difference over the last 4.5 s of the anticipation period, shown for the 10-Hz, carrier-only 0-Hz, and 40-Hz protocols under active stimulation (left) and sham stimulation (right). Bars show group means and error bars show s.e.m. ($n = 20$ per protocol, assigned between participants; individual participants are shown in **Figure 4**). The top bracket shows the primary planned contrast, computed on each participant's active-minus-sham change in the Threat-vs-Safe difference, which isolates the effect of protocol from stable between-subject differences (weights -2, +1, +1; $t(57) = 2.19$, $p = 0.033$, Cohen’s $d = 0.49$). Decomposing this by stimulation condition *post hoc*, the same contrast applied to the active condition alone was significant ($t(57) = 2.81$, $p = 0.0069$, Cohen’s $d = 0.63$): the Threat-vs-Safe difference was smaller under 10-Hz TIS than under carrier-only 0 Hz stimulation ($t(38) = -2.60$, $p = 0.014$, Cohen’s $d = -0.82$) and than under 40 Hz stimulation ($t(38) = -2.47$, $p = 0.018$, Cohen’s $d = -0.78$), while the two active control protocols did not differ from one another ($t(38) = 0.06$, $p = 0.95$, Cohen’s $d = 0.02$). The corresponding contrast on the sham condition alone was not significant ($t(57) = -0.31$, $p = 0.76$, Cohen’s $d = -0.07$), and no pairwise comparison between protocols reached significance under sham (all $p$’s $> 0.42$). Together, these results indicate that modulation of the pupillary threat response was specific to the 10-Hz protocol among those tested, and emerged only when stimulation was delivered across the anticipatory interval. *$p < 0.05$, **$p < 0.01$, n.s. = not significant.

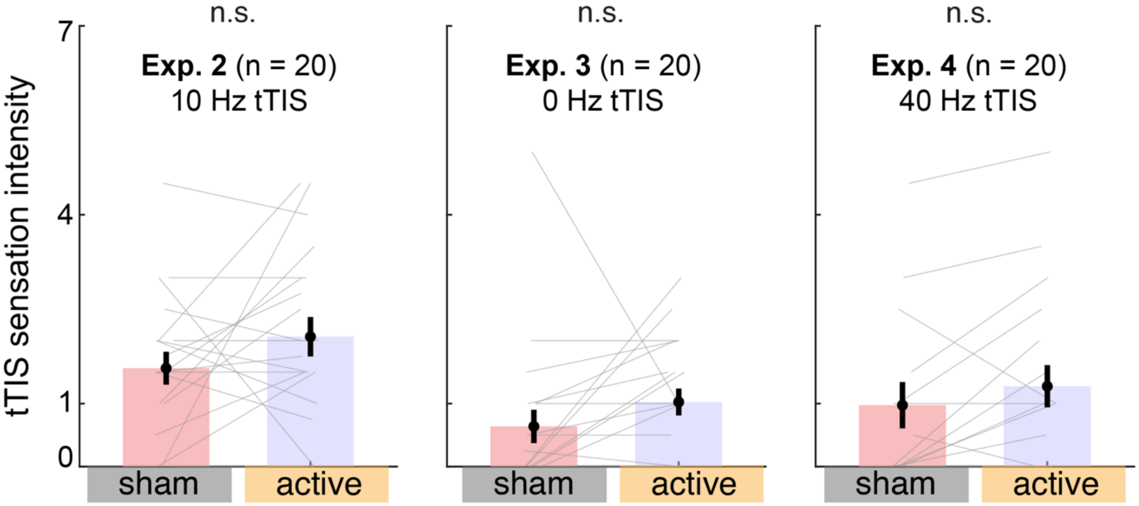


***Supplementary Figure S5*. Stimulation sensation ratings under sham and active stimulation in Experiments 2-4.** Bars show the mean sensation-intensity rating (0-7 scale), with black markers and error bars indicating mean ± s.e.m.; gray dots show individual participants, and gray lines connect each participant's sham and active ratings ($n = 20$ per experiment). Ratings were low throughout, and many participants reported no detectable sensation (47% of sham and 30% of active ratings were exactly 0). Within each experiment, ratings were numerically higher under active than sham stimulation, but paired *t*-tests and Wilcoxon sign-rank tests were both not significant (all $p\text{'s} > 0.05$). Stimulation-induced changes in sensation (active − sham) did not differ across protocols either (**Table S5**).

**Table S1**. **Electric-field simulation and montage optimization parameters**

| Parameter | Value |
| --- | --- |
| Head model | MIDA |
| Conductivity model | Anisotropic |
| Target region | Right Amygdala |
| Electrode shape | Circular |
| Electrode area | 3 $cm^2$ |
| Electrode montage | F10-AF7 and T10-O1 |
| Current per channel | 2.0 mA |
| TI exposure quantity | modulation envelope magnitude (MEM) |
| TI exposure strength (M1) | 0.68 V/m |
| Exposure selectivity (M2) | 4.53 |
| Collateral threshold reference | Target |
| Collateral isopercentile level (p) | 50% |
| Collateral exposure (M3) | 2.75% |

*Note.* Simulations were performed with the TI Planning Tool [4] on the Multimodal Imaging-based Detailed Anatomical (MIDA) head model with anisotropic tissue conductivities. At each voxel the tool computes the modulation-envelope magnitude, denoted $T_{max}$, namely the maximum achievable modulation-envelope amplitude across field orientations. Three exposure metrics are derived from this quantity. TI exposure strength (M1) is the median $T_{max}$ within the target. Exposure selectivity (M2) is the squared ratio of the root mean square $T_{max}$ within the target to that in the non-target brain. Collateral exposure (M3) is the fraction of non-target brain volume with $T_{max}$ exceeding a specified isopercentile threshold. In our simulation, with the threshold referenced to the target at $p = 50\%$, that threshold equals the median target value reported as M1 (0.68 V/m), and 2.75% of non-target brain volume exceeded it. Because MIDA is a single high-resolution reference head, these values characterize the montage rather than any individual participant; between-subject variability in simulated field strength is reported separately in **Figure S1**, which used TI-Toolbox [14] and SimNIBS/CHARM on 18 realistic individual head models built from T1-weighted and diffusion scans. The 3 $cm^2$ electrode area corresponds to the 2 cm diameter circular electrodes described in **Figure S1**.

**Table S2. Baseline digit-judgment accuracy and reaction time (RT) in each experiment**

| Experiment | $n$ | accuracy | average median RT across trials |
| --- | --- | --- | --- |
| Exp1 (No Stim) | 20 | 99.0 ± 0.4% | 1152 ± 68 ms |
| Exp2 (TIS 10 Hz) | 20 | 95.6 ± 2.3% | 1160 ± 85 ms |
| Exp3 (TIS 0 Hz) | 20 | 99.4 ± 0.4% | 1394 ± 63 ms |
| Exp4 (TIS 40 Hz) | 20 | 98.3 ± 0.7% | 1414 ± 67 ms |
| All (pooled) | 80 | 98.1 ± 0.6% | 1280 ± 38 ms |

*Note.* Values are mean ± s.e.m. across participants. For each participant, accuracy is the percentage of correct odd/even judgments and RT is the median reaction time across trials. Accuracy exceeded 95% in every experiment, indicating that participants attended to the digit stream.

**Table S3. Analysis based on raw pupil size in arbitrary units in TIS experiments**

| **Experiment/Protocol** | ***Digit block*** | ***Affective block*** | | **Effect for stimulation/affective blocks** |
|---|---|---|---|---|
| | ***No stim.*** | ***Sham/No stim.*** | ***Active*** | |
| Exp1 (no stimulation) | | | | |
| *Threat* | 123 (29) | 112 (26) | | Cue: $F(1,19) = 4.53$, $p = 0.047$, $\eta^2_p = 0.192$ |
| *Safe* | 128 (26) | 64 (24) | | Block: $F(1,19) = 5.10$, $p = 0.036$, $\eta^2_p = 0.212$ |
| | | | | Cue × Block: $F(1,19) = 8.74$, $p = 0.008$, $\eta^2_p = 0.315$ |
| Exp2 (TIS 10 Hz) | | | | |
| *Threat* | 122 (28) | 132 (20) | 120 (16) | Cue: $F(1,19) = 2.66$, $p = 0.12$, $\eta^2_p = 0.123$ |
| *Safe* | 117 (34) | 90 (18) | 132 (19) | Stim: $F(1,19) = 2.15$, $p = 0.16$, $\eta^2_p = 0.102$ |
| | | | | Cue × Stim: $F(1,19) = 12.39$, $p = 0.002$, $\eta^2_p = 0.395$ |
| Exp3 (TIS 0 Hz) | | | | |
| *Threat* | 47 (13) | 70 (8) | 72 (10) | Cue: $F(1,19) = 15.67$, $p < 0.001$, $\eta^2_p = 0.452$ |
| *Safe* | 44 (15) | 57 (8) | 55 (8) | Stim: $F(1,19) = 0.00$, $p = 0.96$, $\eta^2_p < 0.001$ |
| | | | | Cue × Stim: $F(1,19) = 0.21$, $p = 0.65$, $\eta^2_p = 0.011$ |
| Exp4 (TIS 40 Hz) | | | | |
| *Threat* | 54 (11) | 76 (9) | 70 (7) | Cue: $F(1,19) = 6.73$, $p = 0.018$, $\eta^2_p = 0.262$ |
| *Safe* | 46 (9) | 54 (6) | 57 (6) | Stim: $F(1,19) = 0.11$, $p = 0.74$, $\eta^2_p = 0.006$ |
| | | | | Cue × Stim: $F(1,19) = 0.59$, $p = 0.45$, $\eta^2_p = 0.030$ |

*Note*. Values are mean (s.e.m.) across participants (n = 20 per experiment) of the baseline-corrected pupil response, averaged over the 4.5 s preceding the end of the digit sequence, in unstandardized eye-tracker units. Threat and Safe rows give the response in each cue condition. The “Digit block” column is the pre-conditioning digit task, which carried no stimulation in any experiment and therefore serves as a pre-stimulation reference. The rightmost column reports a 2 × 2 repeated-measures ANOVA: Cue × Stimulation (active vs. sham) for Experiments 2-4, and Cue × Block (affective blocks vs. digit task) for Experiment 1, whose affective blocks ran without stimulation, so that the sham and active columns do not apply. Raw pupil units are arbitrary and participant-specific: the eye-tracker returns pupil size in device units, which depend on the participant’s position, their distance from the eye-tracking camera, and their average pupil size. These raw values are not millimeters and carry no absolute meaning. They are interpretable across conditions within a participant, and hence within a row, but not across participants or across experiments. The “Digit block” column makes this explicit: before any stimulation was delivered, mean levels already differ between Experiments 1-2 (~120-125) and Experiments 3-4 (~44-54), potentially reflecting repositioning of the eye-tracker to optimize tracking in each session. Because protocol was assigned between participants, comparison of raw magnitudes across experiments is not appropriate. All tests reported here are therefore within experiment. Cross-protocol comparisons are reported only on the standardized measure (**Figure S4**).

**Table S4. Distress Ratings by Cue and Stimulation Condition in Experiments 2–4**

| Protocol | Sham<br>(threat/safe) | Active<br>(threat/safe) | Stimulation | Cue | Stimulation × Cue |
| --- | --- | --- | --- | --- | --- |
| Exp. 2<br>($\Delta f = 10$ Hz) | 3.38 (0.34)/<br>1.33 (0.12) | 3.55 (0.34)/<br>1.33 (0.13) | $F(1, 19) = 1.00$,<br>$p = 0.33$, $\eta_p^2 = 0.050$ | $F(1, 19) = 43.21$,<br>$p < 0.001$, $\eta_p^2 = 0.690$ | $F(1, 19) = 0.80$,<br>$p = 0.38$, $\eta_p^2 = 0.040$ |
| Exp. 3<br>($\Delta f = 0$ Hz) | 4.10 (0.37)/<br>1.23 (0.08) | 3.95 (0.35)/<br>1.35 (0.13) | $F(1, 19) = 0.01$,<br>$p = 0.91$, $\eta_p^2 = 0.001$ | $F(1, 19) = 70.65$,<br>$p < 0.001$, $\eta_p^2 = 0.790$ | $F(1, 19) = 1.10$,<br>$p = 0.31$, $\eta_p^2 = 0.050$ |
| Exp. 4<br>($\Delta f = 40$ Hz) | 3.60 (0.36)/<br>1.23 (0.08) | 3.53 (0.35)/<br>1.38 (0.12) | $F(1, 19) = 0.38$,<br>$p = 0.55$, $\eta_p^2 = 0.020$ | $F(1, 19) = 50.45$,<br>$p < 0.001$, $\eta_p^2 = 0.730$ | $F(1, 19) = 2.20$,<br>$p = 0.15$, $\eta_p^2 = 0.100$ |

*Note.* Distress associated with each cue was rated on a 1-7 scale at the end of every block; $n = 20$ per protocol. Threat cues were rated as substantially more distressing than Safe cues in every protocol, and this difference did not change reliably with active stimulation.

**Table S5. Sensation ratings by protocol**

| Protocol | Sham (OFF) | Active (ON) | $t$ | df | $p$ | Cohen’s $d$ |
| --- | --- | --- | --- | --- | --- | --- |
| Exp. 2 ($\Delta f = 10$ Hz) | 1.50 (0.26) | 2.00 (0.32) | 1.41 | 19 | 0.17 | 0.32 |
| Exp. 3 ($\Delta f = 0$ Hz) | 0.63 (0.27) | 1.03 (0.21) | 1.31 | 19 | 0.21 | 0.29 |
| Exp. 4 ($\Delta f = 40$ Hz) | 0.98 (0.37) | 1.28 (0.34) | 1.37 | 19 | 0.19 | 0.31 |

*Note.* Ratings on a 0-7 scale (0 = none); cell values are mean (s.e.m.), $n = 20$ per protocol, and $t$ values are for active minus sham. Paired $t$-tests comparing active and sham within each protocol showed no significant difference in sensation ratings, consistent with non-parametric Wilcoxon sign-rank tests (all $p$’s $> .05$). Pooling across protocols ($n = 60$), active stimulation produced a small increase in ratings relative to sham (active vs. sham: $1.43 \pm 0.18$ vs. $1.03 \pm 0.18$; $F(1,57) = 5.42$, $p = .024$, $\eta_p^2 = 0.087$), but the magnitude of this increase did not differ across protocols (Stimulation × Protocol: $F(2,57) = 0.11$, $p = .893$, $\eta_p^2 = 0.004$), nor did it follow the planned contrast that characterized the pupil data ($t(57) = -0.41$, $p = .68$, Cohen's $d = -0.11$). Comparing protocols separately within each condition likewise yielded no significant differences under sham ($F(2,57) = 2.11$, $p = 0.13$, $\eta_p^2 = 0.069$) or active stimulation ($F(2,57) = 2.97$, $p = 0.06$, $\eta_p^2 = 0.094$). Combined with the spread of sensation ratings even under sham stimulation (**Figure S5**), a general increase in mild perceived stimulation intensity from sham to active stimulation is unlikely to explain the pupil effect under 10-Hz TIS.
